# Pharmacologic induction of GPNMB as a cytoprotective mechanism in human cardiomyocytes

**DOI:** 10.64898/2026.12.22.776213

**Authors:** Cassidy J. Kline, Heinz Hammerlindl, Daisy Brambila, Benjamin B. Borrman, Lee Rao, Li Li, Jong Sung Kim, Steven J. Altschuler, Lani F. Wu, Susan Q. Shen

## Abstract

Pharmacotherapies largely rely on neutralizing injurious stimuli or inhibiting pathogenic pathways. A less explored strategy is to mobilize endogenous protective mechanisms. Using antipsychotics as chemical perturbations, we identify GPNMB as a pharmacologically inducible mediator of endogenous cytoprotection. The first-generation antipsychotic chlorpromazine protected a human cardiomyocyte cell line from hydrogen peroxide-induced injury and increased GPNMB mRNA and protein levels. GPNMB knockdown attenuated this protection, whereas exogenous GPNMB conferred protection. In human iPSC-derived cardiomyocytes, chlorpromazine increased GPNMB protein and protected against contractility-associated deficits and apoptosis caused by cadmium, an environmental toxicant. Whereas macrophage-derived GPNMB had previously been implicated in cardioprotection, our findings identify cardiomyocytes themselves as a pharmacologically inducible source of this factor. These results exemplify a broader therapeutic strategy of using pharmacologic agents to enable vulnerable cells to produce their own medicine against cellular stressors.

## INTRODUCTION

Therapeutic development has largely focused on neutralizing sources of injury or inhibiting pathways that mediate damage. An alternative strategy is to activate endogenous mechanisms that trigger cells to produce their own therapeutic factors, effectively enabling cells to manufacture their own medicine. The therapeutic potential of this approach is exemplified by recent clinical approval of activators of NRF2 (*NFE2L2*), a master transcriptional regulator of oxidative stress response (Wang et al., 2023). However, the broader repertoire of endogenous cytoprotective mechanisms that can be pharmacologically mobilized is largely unknown.

Oxidative stress, which occurs when reactive oxygen species (ROS) overwhelm cellular redox homeostasis, contributes to cellular injury across numerous diseases. Antipsychotics have been reported to mitigate or exacerbate oxidative stress depending on the compound and biological context (Lepping et al., 2011; Sommerfeld-Klatta et al., 2024). We therefore hypothesized that antipsychotics could serve as tools to identify endogenous cytoprotective factors that cells can deploy against oxidative injury. We examined cardiomyocytes, a cell type highly susceptible to oxidative injury in cardiovascular disease and environmental toxicant exposure (D’Oria et al., 2020).

## RESULTS

To identify compounds that modulate oxidative stress responses, we examined the effects of antipsychotics on AC16 human cardiomyocytes (Davidson et al., 2005). We used Cell Painting, a microscopy-based approach for high-dimensional morphological analysis of cells stained with fluorescent dyes (Seal et al., 2025). We tested a panel of eight antipsychotics spanning a range of clinical uses and pharmacologic profiles (asenapine, cariprazine, chlorpromazine, clozapine, fluphenazine, haloperidol, quetiapine, and thioridazine). Based on dose-response curves, 4 µM was selected to minimize baseline phenotypic perturbations (**Fig. 1A**). Next, we examined whether these antipsychotics (at 4 µM) altered cellular responses to hydrogen peroxide (H_2_O_2_), a classical oxidative stressor. Co-treatment with the first-generation antipsychotic chlorpromazine significantly attenuated H_2_O_2_-induced morphological changes by 24 hours, in contrast to the other antipsychotics, including the commonly prescribed second-generation antipsychotic quetiapine (**Fig. 1B and C**). Next, we assessed whether the morphological changes corresponded to differences in cell viability and/or ROS accumulation. We first confirmed that alamarBlue, a metabolic activity-based viability assay, detected a significant dose-dependent reduction in viability following H_2_O_2_ exposure (**Fig. 1D**). Co-treatment with chlorpromazine, but not quetiapine, improved viability (**Fig. 1E**) and reduced ROS accumulation as detected by PhenoVue ROS-570 dye at 24 hours (**Fig. 1F and G**). Together, these results provide evidence that chlorpromazine protects against H_2_O_2_-induced injury in AC16 cells.

**Figure 1.**
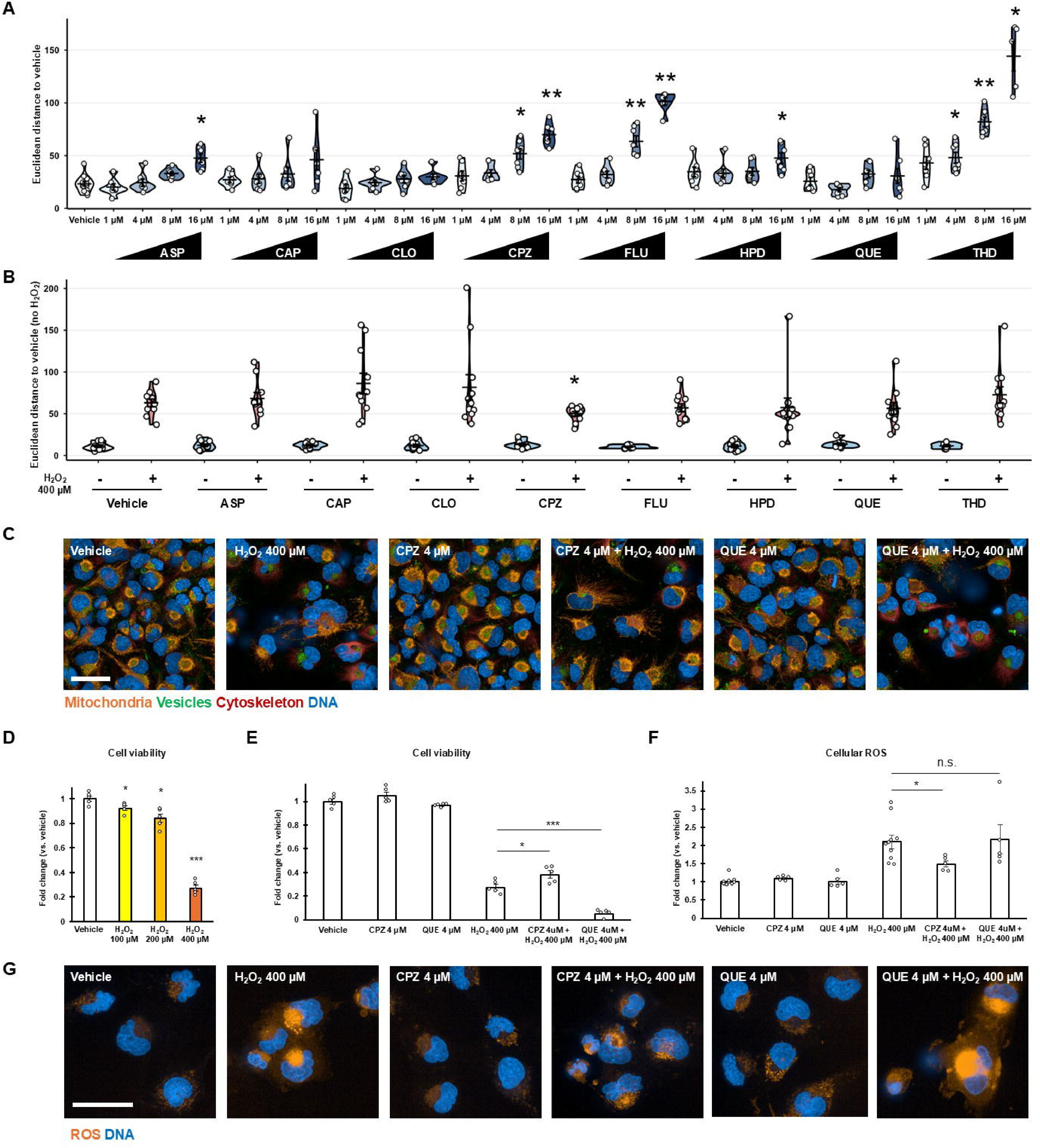
Chlorpromazine (CPZ) protects AC16 human cardiomyocytes against H_2_O_2_-induced oxidative stress. AC16 cells were treated with compounds for 24 h. **(A)** Dose-dependent effects of antipsychotics on cellular morphology assessed by high-dimensional phenotypic profiling using PhenoVue Live Cell Painting. Euclidean distance between each well and the centroid of vehicle-treated wells was calculated using PC1-10. Pairwise two-tailed Wilcoxon rank-sum tests with Holm adjustment, comparison to vehicle. **(B)** Phenotypic profiling following co-treatment with antipsychotics (4 µM) and H_2_O_2_ (400 µM). Two-tailed Welch’s t-test, comparison to H_2_O_2_ alone. **(C)** Representative images of cells stained with PhenoVue Live Cell Painting dyes. **(D)** Cell viability measured by alamarBlue across increasing H_2_O_2_ concentrations. Two-tailed Welch’s t-test with Holm correction, comparison to vehicle. Co-exposure of H_2_O_2_ with chlorpromazine (CPZ) but not quetiapine (QUE) **(E)** preserved cell viability based on alamarBlue (two-tailed Welch’s t-test with Holm correction) and **(F)** decreased ROS accumulation based on PhenoVue ROS-570 dye (two-tailed Welch’s t-test with Holm correction). **(G)** Representative images of cells stained with PhenoVue ROS-570 dye and Hoechst. Scale bar, 50 µm. ASP, asenapine; CAP, cariprazine; CLO, clozapine; CPZ, chlorpromazine; FLU, fluphenazine; HPD, haloperidol; QUE, quetiapine; THD, thioridazine. Scale bars: 50 µm. Error bars indicate ± SEM. *P < 0.05, **P < 0.01, ***P < 0.001.

Next, to investigate the mechanism underlying chlorpromazine-mediated cytoprotection, we conducted RNA-seq on AC16 cells treated with chlorpromazine (4 µM) or vehicle for 24 hours. Since NRF2 is known to induce genes involved in protection against oxidative stress, we first searched for a signature of NRF2 activation. None of the six canonical NRF2 targets examined (Morgenstern et al., 2024) were differentially expressed (**Fig. 2A**). Instead, the top differentially expressed gene was glycoprotein nonmetastatic melanoma protein B (*GPNMB*), a transmembrane glycoprotein whose secreted extracellular domain has been reported to protect against oxidative stress (Long et al., 2025; Hasanova et al., 2026). *GPNMB* mRNA was induced approximately two-fold within 24 hours of chlorpromazine treatment, with sustained upregulation at 48 hours (**Fig. 2A and B**). Upon examining premature (intron-containing) and mature *GPNMB* transcripts by qRT-PCR, we found that chlorpromazine significantly upregulated both, whereas quetiapine induced neither (**Fig. 2C**). Furthermore, chlorpromazine but not quetiapine increased GPNMB protein levels in cell lysate and conditioned media, as measured by ELISA (**Fig. 2D**). Together, these findings suggest that chlorpromazine promotes GPNMB transcription, production, and secretion (**Fig. 2E**).

**Figure 2.**
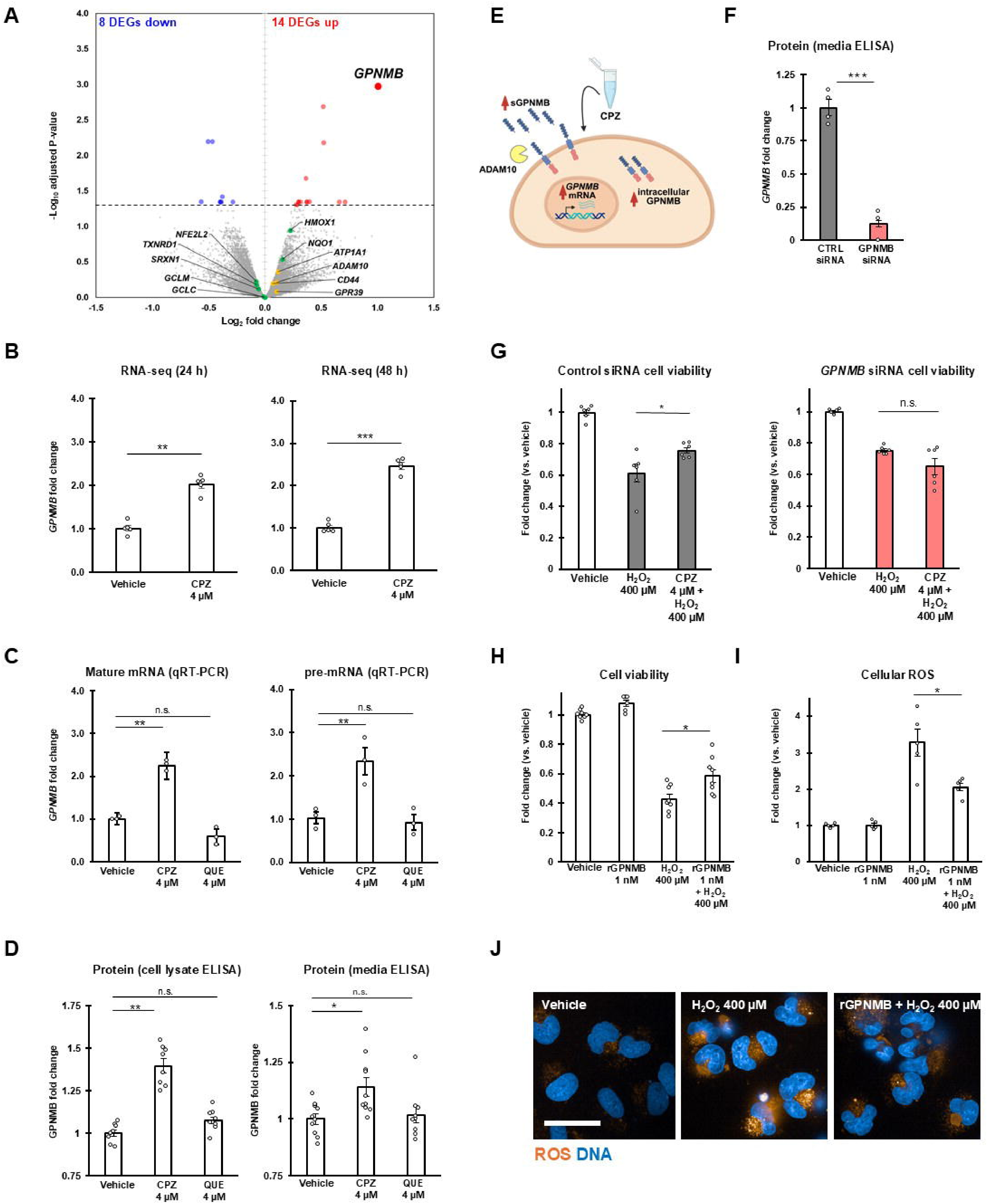
GPNMB mediates chlorpromazine (CPZ)-induced protection against H_2_O_2_ **in AC16. (A)** Volcano plot of RNA-seq from AC16 cells treated with CPZ 4 µM for 24 h. Highlighted: *GPNMB* (red), GPNMB processing/signaling-related genes (orange) and *NRF2* (*NFE2L2*)-related genes (green). Dotted horizontal line: FDR-corrected p-value of 0.05. The number of up vs. down differentially expressed genes (DEGs) meeting this threshold is noted. **(B)** RNA-seq quantification of *GPNMB* expression after 24 h (from panel A) or 48 h of CPZ treatment. FDR-corrected p-values. **(C)** qRT-PCR quantification of mature (exon-exon primers) and premature (intron-exon primers) *GPNMB* transcripts following 24 h treatment with 4 µM CPZ or quetiapine (QUE). Expression was normalized to *RPL13A* (reference gene). One-way ANOVA with two-tailed Dunnett’s test. **(D)** GPNMB protein levels in cell lysate and conditioned media following treatment with CPZ or QUE (4 µM), measured by ELISA and normalized to cell count. One-way ANOVA with two-tailed Dunnett’s test. **(E)** Schematic of GPNMB. Note cleavage by ADAM10 to release extracellular GPNMB. **(F)** *GPNMB* siRNA reduced GPNMB levels in conditioned media (collected 72 h after transfection) by 87.4% compared to siRNA control, as measured by ELISA. Two-tailed Welch’s t-test. **(G)** AC16 cells were treated with control or *GPNMB* siRNA for 72 h, exposed to H_2_O_2_ and/or CPZ during the final 48 h, and assessed for viability (alamarBlue). Two-way ANOVA for the siRNA × treatment interaction, p < 0.01. Bonferroni-adjusted simple effects comparisons. **(H)** Recombinant GPNMB (rGPNMB) 1 nM protected against H_2_O_2_, as assessed by viability (alamarBlue) and **(I)** ROS accumulation (PhenoVue ROS-570). Two-tailed Welch’s t-test with Holm correction compared to H_2_O_2_. **(J)** Representative images of cells stained with PhenoVue ROS-570 dye and Hoechst. Scale bar, 50 µm. Error bars indicate ± SEM. *P < 0.05, **P < 0.01, ***P < 0.001.

We next investigated the role of GPNMB in chlorpromazine-mediated protection against H_2_O_2_-induced injury. First, we used siRNA to knock down GPNMB expression (**Fig. 2F**). Unlike control siRNA, *GPNMB* siRNA attenuated the protective effect of chlorpromazine against H_2_O_2_-induced loss of viability (alamarBlue) (**Fig. 2G**). Second, to assess sufficiency, we tested the effect of adding recombinant GPNMB (rGPNMB), i.e., the extracellular domain. Addition of rGPNMB to the media significantly increased cell viability and decreased ROS accumulation following H_2_O_2_ exposure (**Fig. 2H and I**). Together, these findings provide evidence for a functional contribution of GPNMB to chlorpromazine-mediated cytoprotection against H_2_O_2_ in AC16.

We then asked whether chlorpromazine-mediated protection extends beyond H_2_O_2_ to other sources of oxidative stress. Cadmium, an environmental toxicant found in cigarette smoke and industrial emissions, is particularly toxic to cardiomyocytes (Limaye and Shaikh, 1999). In AC16 cells, cadmium alone inhibited cell growth, while co-treatment with chlorpromazine mitigated the growth deficit (**Fig. 3A and B**). To investigate a possible role for GPNMB, we treated cells with GI254023X, an inhibitor of ADAM10 (Nishida et al., 2025), which is a metalloprotease that cleaves GPNMB and thereby releases its extracellular domain (**Fig. 2E**). Indeed, GI254023X attenuated chlorpromazine-mediated protection against cadmium-induced growth deficits (**Fig. 3C**); conversely, rGPNMB conferred protection (**Fig. 3D**). Together, these findings implicate GPNMB in chlorpromazine-mediated protection and demonstrate that extracellular GPNMB is sufficient to mitigate cadmium-induced deficits.

**Figure 3.**
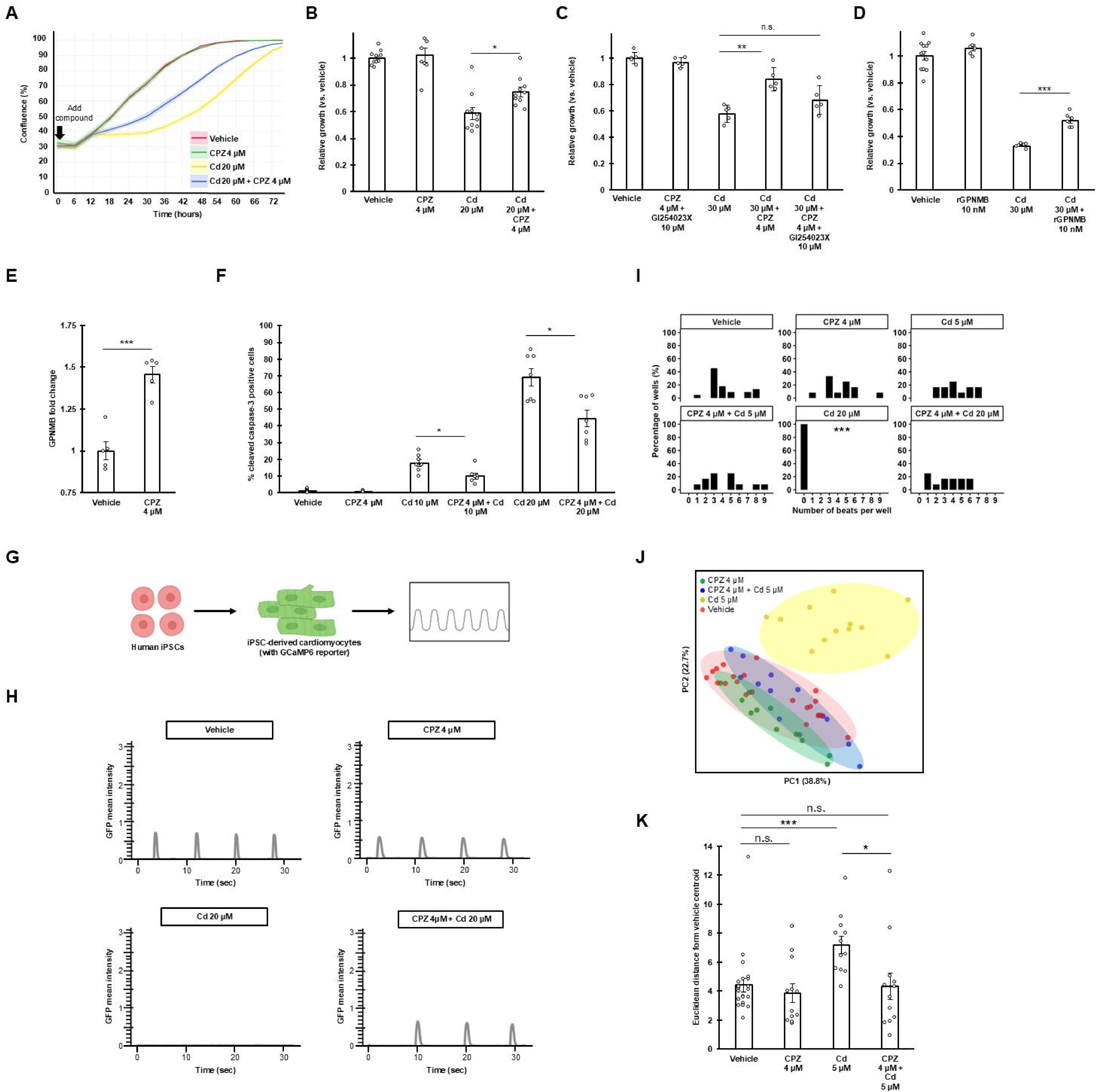
Chlorpromazine (CPZ) confers functional protection against cadmium (Cd) in AC16 and human iPSC-derived cardiomyocytes. **(A)** Growth curves (confluence) of AC16 cells co-treated with CPZ and/or Cd, added immediately after a baseline scan at time 0. **(B)** Relative growth as fold-change in confluence (at 42 h vs. 6 h) from panel A. Two-tailed Welch’s t-test. **(C)** Relative growth as fold-change in confluence (at 66 h vs. 6 h) of AC16 cells treated with CPZ, Cd, and/or the ADAM10 inhibitor GI254023X. Two-tailed Welch’s t-test with Holm correction compared to Cd. **(D)** Relative growth of AC16 cells pretreated with recombinant GPNMB (rGPNMB) for 24 h followed by washout and treatment with Cd for 36 h. Growth was quantified relative to immediately after cadmium addition. Two-tailed Welch’s t-test. **(E)** GPNMB levels in conditioned media of human iPSC-derived cardiomyocytes following 24 h of CPZ treatment, measured by ELISA (normalized to total protein). Two-tailed Welch’s t-test. **(F)** Percentage of cleaved caspase-3 iPSC-derived cardiomyocytes, quantified by immunofluorescence microscopy in human iPSC-derived cardiomyocytes co-treated with CPZ (4 µM) and/or Cd (10 or 20 µM) for 72 h (14 wells for vehicle; 7 wells per treatment condition). Two-tailed Welch’s t-test with Holm correction. **(G)** Schematic of GCamP6-expressing human iPSC-derived cardiomyocytes, in which GFP intensity reflects contractility-associated calcium transients. **(H)** Representative baseline-corrected GCaMP6 traces (one well per trace) after addition of CPZ and/or Cd (20 µM). **(I)** Histogram of peak count per ~32 second recording (22 wells for vehicle; 12 wells per treatment condition). Two-tailed pairwise Wilcoxon rank-sum test with Holm correction. **(J)** Principal component analysis (PCA) of calcium-transient waveform features following lower-dose Cd treatment (5 µM) (22 wells for vehicle; 12 wells per treatment condition). **(K)** Euclidean distance from each well to the centroid of vehicle wells was calculated using PC1-5. Two-tailed pairwise Wilcoxon rank-sum test with Holm correction. Error bars indicate ± SEM. *P < 0.05, **P < 0.01, ***P < 0.001.

Lastly, we examined whether chlorpromazine protects against cadmium toxicity in human induced pluripotent stem cell (iPSC)-derived cardiomyocytes, a more physiologically relevant model that shows spontaneous contractile activity (Shen et al., 2018). Using wild-type iPSC-derived cardiomyocytes, we first confirmed that chlorpromazine increased GPNMB protein in conditioned media (**Fig. 3E**). We next used WTC11-GCaMP6 iPSC-derived cardiomyocytes to assess both cell survival and function (Maddah et al., 2015). Cadmium induced dose-dependent apoptosis, as assessed by cleaved caspase-3 immunostaining (Chen et al., 2015), which was significantly mitigated by chlorpromazine co-treatment (**Fig. 3F**). To assess functional protection, we conducted an *in vitro* beating assay, using GFP intensity traces to capture calcium transients associated with contractility (Maddah et al., 2015) (**Fig. 3G**). Whereas chlorpromazine alone had minimal effects on GFP transients, cadmium (20 μM) markedly disrupted beating. Chlorpromazine co-treatment maintained beating rates comparable to those of vehicle-treated wells (**Fig. 3H and I**). At a lower concentration, cadmium (5 μM) did not significantly alter beating rates. To assess for more subtle effects of cadmium, we conducted principal component analysis (PCA) of waveform features. This revealed that chlorpromazine shifted cadmium-treated cells toward the vehicle phenotype, as quantified by Euclidean distances (**Fig. 3J and K**). Together, these findings demonstrate that, in addition to inducing GPNMB production, chlorpromazine attenuated cadmium-induced apoptosis and preserved beating activity in human iPSC-derived cardiomyocytes.

## DISCUSSION

GPNMB produced by macrophages and other immunocompetent cells has previously been shown to protect cardiomyocytes and other cell types against oxidative stress (Ramadoss et al., 2024). Our findings extend this paradigm, demonstrating across two cellular models (AC16 and iPSC-derived cardiomyocytes) that human cardiomyocytes themselves can be pharmacologically induced to produce GPNMB. We further establish a functional role for GPNMB in chlorpromazine-mediated cytoprotection in AC16 cells. These findings motivate future studies to establish GPNMB’s role in human iPSC-derived cardiomyocytes, identify additional pharmacologic inducers, elucidate mechanisms of induction, and assess the generalizability of this response across disease contexts. Overall, our findings suggest that latent cellular self-defense programs constitute a pharmacologically accessible therapeutic space.

## Data, Materials, and Software Availability

Raw and processed RNA-seq data have been deposited at Gene Expression Omnibus (GEO) under accession number GSE335771. No new analysis tools were developed in this study. Data and source code have been deposited in Zenodo (doi: 10.5281/zenodo.23127307).

## Acknowledgments

SQS was supported by the Nellie Ball Trust, NIA/NIH R38AG070171, NIMH/NIH R25MH0602, NIEHS/NIH P30ES030284, and NIDA/NIH DP1DA063504. CJK and JSK were supported by NIEHS/NIH P30ES005605. We thank Bruce Conklin for WTC11-GCaMP6 iPSC cells.

## Author contributions

SQS, SJA, LFW, JSK, and LL designed research. SQS, CJK, HH, DB, and BBB performed research. SQS, CJK, HH, DB, and LR analyzed data. CJK and SQS wrote the paper.

## METHODS

AC16 human cardiomyocytes were treated with antipsychotics, H_2_O_2_, or cadmium as indicated. Phenotypic profiling (Live Cell Painting) was conducted with high-content confocal imaging, cell viability with alamarBlue, and cell growth with longitudinal bright-field imaging. Transcriptomic responses to antipsychotic treatment were assessed by mRNA-seq, with GPNMB expression subsequently evaluated by qRT-PCR and ELISA. The necessity for GPNMB in chlorpromazine-mediated cytoprotection was tested using siRNA-mediated knockdown, and its sufficiency was tested using recombinant GPNMB. Findings were further evaluated in human iPSC-derived cardiomyocytes. GPNMB production following chlorpromazine treatment was measured by ELISA, apoptosis by cleaved caspase-3 immunofluorescence, and functional responses to cadmium and chlorpromazine were assessed in GCaMP6-expressing iPSC-derived cardiomyocytes by live-cell calcium imaging and waveform analysis. Each of the three iPSC-derived cardiomyocyte experiments (Fig. 3E, 3F, and 3H–K) used an independent differentiation batch, with N denoting replicate wells within each batch. Additional details are provided in Supplemental Information.

## SUPPLEMENTAL METHODS

### Cell culture

AC16 (immortalized adult human ventricular cardiomyocyte cell line) was purchased from ATCC (Cat #CRL-3568). Cells were expanded and tested for *Mycoplasma* with the MycoAlert Mycoplasma Detection Kit (Lonza Cat #LT07-318) by the Iowa Institute of Human Genetics at the University of Iowa. Cells were cultured in AC16 media (DMEM/F-12 (Thermo Fisher Cat #11320033) supplemented with 12.5% FBS and 1% penicillin/streptomycin). Cells were passaged with 0.25% trypsin-EDTA every ~3-4 days at ~70-80% confluency in 75 cm^2^ flasks within a humidified 37 °C incubator with 5% CO_2_. Cells were stored in cryovials in liquid nitrogen in AC16 media with 10% DMSO, and from a single cryovial, cells were passaged and maintained in culture for a maximum of 6 weeks after thawing.

### Live Cell Painting

AC16 cells were seeded at a density of 2,000 cells per well 70 µL in 384-well PhenoPlates (Revvity), with the edge wells filled with water to avoid evaporation and edge effects. Cells were incubated in culture for 24 hours, then the treatment compounds or vehicle (0.1% DMSO) were added and incubated for another 24 hours. At the end of compound treatment, the media was replaced with 40 µL media containing PhenoVue Live Cell Painting Kit dyes (Revvity Cat #PLIVCP14) with a final concentration of 0.5x the manufacturer-recommended concentration. The cells were incubated with the dyes for 4 hours, and the plate was imaged using the spinning disk confocal mode on the Operetta CLS (Revvity) with a 40X water immersion objective, using 2 vertical planes and capturing across 5 field of views per well. The phenotypic features (2,614) were extracted from the maximum projection images using Harmony v5.3 according to manufacturer protocol. Wells with less than 5 nuclei were excluded in the analysis. Principal component analysis (PCA) was conducted on all features (scaled) and all conditions for each experiment. The Euclidean distance of each well to the centroid of the vehicle wells was calculated using plotly_express v0.4.1 in Python v3.13 with PC1-10, which explained 78.2% of the variance for the single antipsychotic dose curve experiment (**Fig. 1A**) and 79.8% of the variance for the H_2_O_2_-antipsychotic combination experiment (**Fig. 1B**).

### ROS assay

AC16 cells were seeded at a density of 3,000 cells per well in 100 µL AC16 media in 96-well PhenoPlates (Revvity), with edge wells filled with water to minimize evaporation and edge effects. After 24 hours, the media was replaced with fresh media containing treatment compounds or vehicle (0.1% DMSO), and cells were incubated for another 24 hours. Following treatment, cells were gently washed with warm HBSS and incubated in warmed AC16 media containing PhenoVue ROS-570 total oxidative stress indicator (2 µM; Revvity Cat #CP15DR) and Hoechst 33342 trihydrochloride (1:20,000; Thermo Fisher Cat #H3570) for 1 hour in the dark at 37°C with 5% CO_2_. The dye-containing media was then replaced with warm phenol red-free DMEM/F-12 (Thermo Fisher Cat #21041025). Plates were immediately imaged using the spinning disk confocal mode of the Operetta CLS (Revvity) with a 40x water immersion objective, acquiring 2-3 vertical planes across 6-7 fields of view per well. Using maximum projection images, Harmony v5.3 analysis software was used to quantify the integrated ROS channel intensity in the region surrounding each nucleus. Per-cell ROS intensities were averaged across cells within each well.

### alamarBlue cell viability assay

AC16 cells were seeded and treated as described for the ROS assay. Following the 24-hour treatment, cells were washed with warm D-PBS, and AC16 media containing alamarBlue HS Cell Viability Reagent (Invitrogen Cat #A50101) (at 10% final concentration) was added. Cells were incubated in the dark at 37°C with 5% CO_2_ for 3-4 hours. The media was transferred to clear 96-well Costar plates (Corning Cat #3596), and absorbance was measured at 570 nm and 600 nm (reference wavelength) using a multimodal plate reader. Cell viability was quantified according to the manufacturer’s instructions.

### Compounds

Antipsychotic drugs were purchased as follows: asenapine maleate (MedChemExpress Cat #HY-11100), cariprazine hydrochloride (MedChemExpress Cat #HY-14763A), chlorpromazine hydrochloride (MilliporeSigma Cat #215921), clozapine (Selleck Cat #S2459), fluphenazine dihydrochloride (Selleck Cat #S4569), haloperidol hydrochloride (Selleck Cat #E7849), quetiapine hemifumarate (MedChemExpress Cat #HY-B0031), thioridazine hydrochloride (MedChemExpress Cat #HY-B0965). Powders were dissolved in DMSO at 100 mM with ultrasonication for 30 minutes with heat. Freshly opened H_2_O_2_ (MilliporeSigma Cat #H1009-100ML) was diluted to 100 mM in sterile deionized water, aliquoted for single use, and stored at 4°C. GI254023X (MedChemExpress Cat #HY-19956) was dissolved in DMSO at 100 mM. Cadmium chloride (MilliporeSigma Cat #202908) was dissolved in sterile water at 100 mM. Recombinant GPNMB (rGPNMB) (Sino Biologics Cat #11305-H08H-100) was reconstituted in sterile water at 10 µM. Aliquots were stored at −20 °C for up to 1 month and at −80 °C for long-term storage.

### Bright field image acquisition and analysis for growth experiments

Images were acquired using the CELLCYTE X live cell imaging system with the 10x objective. Confluency was determined by the CELLCYTE real-time data analysis software. For 96-well plates, 4 fields of view were captured per well and averaged. Fields of view that were out of focus or had a confluency measurement that was more than 3 times above or below the standard deviation across fields of view for a given condition were excluded.

### RNA-seq sample preparation, sequencing, and analysis

AC16 cells were seeded at a density of 60,000 cells in 2 mL of media per well (one biological replicate) in 6-well plates and treated the next day with compound or vehicle (0.1% DMSO) for the specified duration (24 h or 48 h). Cell pellets were harvested by trypsinization, centrifugation, and two washes with cold PBS, counted with CellDrop BF (DeNovix), and resuspended in DNA/RNA Shield (Zymo Cat #R1100). For each sample, an aliquot of 50 µL containing 200,000-250,000 cells was shipped at ambient temperature to Plasmidsaurus. RNA extraction, library preparation, sequencing, and differential expression analysis were conducted by Plasmidsaurus. Total RNA was extracted with a bead-based method and quantified with a fluorescence-based plate-reader assay for normalization prior to library preparation. Polyadenylated RNA was captured with oligo-dT primers with sample barcodes and unique molecular identifiers (UMIs), reverse transcribed to cDNA, and prepared as Illumina libraries with 3’ end counts followed by sequencing on Illumina NovaSeq X Plus. FASTQ files were generated and demultiplexed using BCL Convert v4.3.6 and fqtk v0.3.1. Reads were processed with FastP v0.24.0 for poly-X trimming, 3′ quality trimming, filtering to a minimum Phred score of 15, and exclusion of reads shorter than 50 bp. Filtered reads were aligned (STAR aligner v2.7) to human genome build GRCh38 Ensembl 114 with removal of non-canonical splice junctions and output of unmapped reads, followed by coordinate sorting of BAM files (samtools v1.21). PCR and optical duplicates were removed using UMI-based deduplication (UMICollapse v1.1.0). Mapping quality was assessed with RustQC v0.2.1 and MultiQC v1.33. Gene expression was quantified using featureCounts (subread package v2.1.1) with strand-specific counting, fractional assignment of multi-mapping reads, exon and 3′ UTR feature definitions, and grouping by gene_id. Final count matrices were annotated with gene biotype and metadata from the reference GTF file. Differential expression analysis was performed using edgePython v0.2.5 after correction for library size and composition biases with edgeR. Raw and processed RNA-seq data are deposited in Gene Expression Omnibus (GEO) accession GSE335771.

### qRT-PCR

Total RNA was extracted from cell pellets using RNeasy Lipid Tissue Mini Kit (Qiagen Cat #74804) with on-column DNase I (Qiagen Cat #79254) digestion according to manufacturer protocol. The RNA integrity and concentration were determined using the Agilent Model 2100 Bioanalyzer at the University of Iowa Human Genomics Core. Total RNA (1 µg) was reverse-transcribed to cDNA using random primers with the High Capacity cDNA Reverse Transcription Kit (Applied Biosystems Cat #4368814) according to manufacturer protocol, with addition of 40 U/µL RNase inhibitor (New England Biolabs, M0314L). PCR reactions were conducted with iQ Sybr Green Supermix (Bio-Rad Cat #1708880) using primers for *GPNMB* spanning an exon-exon junction (forward: 5’ AACCTTTTCCTCACCACCCC 3’, reverse: 5’ GAGGCCCAAGTGTCACATTG 3’) and primers for *GPNMB* spanning an intron-exon junction (forward: 5’ GCTAGTCTTTAAGGAACAGCTTC 3’, reverse: 5’ TCTCACTGAACATCGTCCCA 3’). Expression was normalized to the reference gene *RPL13A* (forward: 5’ AAAAGCGGATGGTGGTTCCT 3’, reverse: 5’ GCTGTCACTGCCTGGTACTT 3’). The Applied Biosystems QuantStudio 7 system was used for PCR and analysis.

### GPNMB siRNA

Accell siRNA predesigned pools were ordered from Horizon Discovery (Cat #E-011741-00 for human *GPNMB* and Cat #D-001910-01 for non-targeting control) and used according to manufacturer protocol. AC16 cells were seeded at a density of 2,500 cells in 100 µL AC16 media (with 12.5% FBS as described above) per well into the central 60 wells of 96-well PhenoPlates (Revvity), with the edge wells filled with water. Cells were incubated in culture for 24 hours and then washed with warm PBS twice. Media was replaced with 40 µL serum-free media containing the control siRNA control or *GPNMB* siRNA at a final concentration of 1 µM. Samples for siRNA experiments were assessed after 72 hours of siRNA treatment.

### AC16 GPNMB ELISA

For GPNMB ELISA experiments, AC16 cells were seeded in regular media and switched 24 hours later to serum-free DMEM-F12 media. For the media, the collection plate was spun down at 300g for 10 minutes at 4 °C to pellet any debris, and the supernatant was transferred to a fresh tube (six wells in a 96 well plate were pooled for each ELISA replicate) and stored at −80 °C. After collection of media samples, cell counts were quantified for ELISA normalization. Cell count was obtained by incubating cells with serum-free DMEM-F12 media containing Hoechst 33342 trihydrochloride (1 in 20,000) for 45 minutes (Thermo Fisher Cat #H3570) followed imaging in spinning disk confocal mode on the Operetta CLS (Revvity) with a 20X air objective, using nuclear segmentation in Harmony v5.3 software. For cell lysates, immediately after Hoechst imaging, the cells were washed with cold D-PBS and lysed with 40 µL per well of cold RIPA buffer (Sigma-Aldrich R0278) with protease inhibitor cocktail (MilliporeSigma Cat #11836170001) for 30 minutes on ice. The cells were suspended by trituration and transferred to 1.5 mL tubes. After centrifugation at 10,000g for 10 minutes at 4°C, the cleared lysates were stored at −80°C. The Human Osteoactivin (GPNMB) ELISA kit from Abcam (Abcam Cat #ab193711) was used according to manufacturer instructions with technical duplicate wells. Absorbance was measured at 450 nm and 570 nm (reference wavelength) using the SpectraMax iD5 plate reader. Technical replicates with coefficient of variance greater than 10% were excluded. Standard curves were fit using a 4-parameter logistic regression on MyCurveFit software.

### iPSC-derived cardiomyocytes GPNMB ELISA

Mature human iPSC-derived ventricular cardiomyocytes (female) were purchased from AXOL Bioscience (AXOL Cat #ax5808), along with a kit containing media, supplement, and coating (AXOL Cat #ax5800). Upon receipt, cells were stored in liquid nitrogen. The cells were thawed and maintained according to the manufacturer protocol. The conditioned cell culture medium was tested for Mycoplasma with the MycoAlert Mycoplasma Detection Kit (Lonza Cat #LT07-318) by the Iowa Institute of Human Genetics at the University of Iowa. Breathe-Easy seals (Sigma-Aldrich Cat #Z380059) were used to prevent evaporation, and edge wells were filled with water. A cell count was obtained using trypan blue on the CellDrop BF (DeNovix) and 50,000 live cells were seeded in 100 µL media into the center 60 wells of a human fibronectin-coated 96-well plate (Grenier Cat #655090) in cardiomyocyte maintenance medium with 10% FBS and 10 µM Y-27632 dihydrochloride per manufacturer protocol. The cells were maintained within a humidified 37°C incubator with 5% CO2 and the media was replaced every other day with warm cardiomyocyte maintenance medium. After 8 days *in vitro*, cardiomyocytes were treated with vehicle (0.1% DMSO) or CPZ (4 µM in 0.1% DMSO) in 50 µL of cardiomyocyte maintenance medium (serum-free) and incubated for 24 hours. Media and cell lysates were collected as described above for the AC16 GPNMB ELISA, with each replicate generated by pooling six wells of a 96-well plate. The Human Osteoactivin (GPNMB) ELISA kit from Abcam (Abcam Cat #ab193711) was used according to manufacturer instructions. Absorbance was measured at 450 nm and 570 nm (reference wavelength) using the Tecan M1000 plate reader. Standard curves were fit using 4-parameter logistic regression on MyCurveFit software with normalization to intracellular protein quantified by Pierce BCA Protein Assay (Thermo Fisher Cat #23227).

### iPSC-derived cardiomyocyte beating assay and high-dimensional waveform analysis

The GCaMP6 and inducible dCas9-KRAB expressing iPSC line in the WTC background was obtained from the Gladstone Institute Stem Cell Core Facility, cultured, and differentiated into cardiomyocytes as previously described (Maddah et al., 2015; Li, Hammerlindl, Shen et al., 2025). Differentiated cardiomyocytes seeded in 384-well PhenoPlates (Revvity), with outer edge wells excluded to avoid evaporation and edge effects, were co-treated with vehicle (0.1% DMSO), chlorpromazine (4 µM), and/or cadmium chloride (5 or 20 µM), with final DMSO concentration matched at 0.1% (v/v) across all wells. Starting 24 hours after compound addition, live-cell GFP signal (reflecting calcium transients) was monitored with the EVOS M7000 Imaging System (Thermo Fisher Scientific) at 37°C with 5% CO_2_ using a 20X objective (30 ms exposure, 30.0 frames/s, ~32 s per well). Whole-field mean GFP intensity traces were extracted per frame and detrended for photobleaching by iterative modified polynomial baseline fitting (IModPoly, degree 9; BaselineRemoval), and peak detection and high-dimensional calcium-transient waveform analysis were conducted using published methods (Li, Hammerlindl, Shen et al., 2025). For principal component analysis (PCA), redundant features were removed, PCA visualization was performed using plotly_express v0.4.1 in Python v3.13, and Euclidean distance from each well to the centroid of vehicle wells was calculated. The first five PCs, which accounted for 90.8% of the total variance, were used.

### iPSC-derived cardiomyocyte immunofluorescence

WTC11-GCaMP6 iPSC-derived cardiomyocytes seeded in 384-well PhenoPlates (Revvity), with outer edge wells excluded, were co-treated with vehicle (0.1% DMSO), chlorpromazine (4 µM), and/or cadmium chloride (10 or 20 µM), with final DMSO concentration matched at 0.1% (v/v) across all wells. After 72 hours of treatment, cells were fixed in 4% paraformaldehyde and immunostained as previously described (Li, Hammerlindl, Shen et al., 2025) using rabbit monoclonal anti-cleaved caspase-3 (CC3) antibody (Abcam Cat #ab32042; 1:1,000) and mouse monoclonal anti-sarcomeric α-actinin antibody (Invitrogen Cat #MA1-22863; 1:200) as primary antibodies, followed by donkey anti-rabbit IgG Alexa Fluor Plus 488 (Invitrogen Cat #A32790; 1:1,000) and donkey anti-mouse IgG Alexa Fluor Plus 647 (Invitrogen Cat #A32787; 1:1,000) as secondary antibodies, with Hoechst 33342 nuclear counterstaining. Cells were imaged in spinning-disk confocal mode on the Operetta CLS (Revvity) with a 20X water immersion objective (2×2 pixel binning, 3 vertical Z-planes, capturing 25 fields of view per well). Image segmentation and single-cell intensity quantification were performed on maximum projection images in Harmony v5.2 (Revvity) by segmenting nuclei in the Hoechst 33342 channel and defining cell boundaries via Find Cytoplasm on the sarcomeric α-actinin (Alexa Fluor 647) channel. Fields with fewer than 200 segmented nuclei and wells with fewer than 10 passing fields were excluded during quality control. Cells were classified as CC3-positive when mean cellular Alexa Fluor 488 intensity exceeded the 99th percentile of pooled vehicle-treated control cells on the same plate (349,964 cells across 14 vehicle wells), such that ~1% of vehicle cells were positive by definition, and the percentage of CC3-positive cells was calculated per well.

## REFERENCES

Chen CY, Zhang SL, Liu ZY, Tian Y, Sun Q. Cadmium toxicity induces ER stress and apoptosis via impairing energy homoeostasis in cardiomyocytes. Biosci Rep. 2015 Apr 10;35(3):e00214. doi: 10.1042/BSR20140170. PMID: 26182376; PMCID: PMC4613727.

Davidson MM, Nesti C, Palenzuela L, Walker WF, Hernandez E, Protas L, Hirano M, Isaac ND. Novel cell lines derived from adult human ventricular cardiomyocytes. J Mol Cell Cardiol. 2005 Jul;39(1):133–47. doi: 10.1016/j.yjmcc.2005.03.003. PMID: 15913645.

D’Oria R, Schipani R, Leonardini A, Natalicchio A, Perrini S, Cignarelli A, Laviola L, Giorgino F. The Role of Oxidative Stress in Cardiac Disease: From Physiological Response to Injury Factor. Oxid Med Cell Longev. 2020 May 14;2020:5732956. doi: 10.1155/2020/5732956. PMID: 32509147; PMCID: PMC7244977.

El-Ashmawy IM, Youssef SA. The antagonistic effect of chlorpromazine on cadmium toxicity. Toxicol Appl Pharmacol. 1999 Nov 15;161(1):34–9. doi: 10.1006/taap.1999.8785. PMID: 10558921.

Hasanova, N., Azizova, G., Bayramova, N. et al. The biological role of osteoactivin (GPNMB): a comprehensive review. J Proteins Proteom (2026). 10.1007/s42485-026-00222-1

Lepping P, Delieu J, Mellor R, Williams JH, Hudson PR, Hunter-Lavin C. Antipsychotic medication and oxidative cell stress: a systematic review. J Clin Psychiatry. 2011 Mar;72(3):273–85. doi: 10.4088/JCP.09r05268yel. Epub 2010 Jun 29. PMID: 20673558.

Li L, Hammerlindl H, Shen SQ, Bao F, Hammerlindl S, Altschuler SJ, Wu LF. A phenopushing platform to identify compounds that alleviate acute hypoxic stress by fast-tracking cellular adaptation. Nat Commun. 2025 Mar 18;16(1):2684. doi: 10.1038/s41467-025-57754-1. PMID: 40102413; PMCID: PMC11920246.

Limaye DA, Shaikh ZA. Cytotoxicity of cadmium and characteristics of its transport in cardiomyocytes. Toxicol Appl Pharmacol. 1999 Jan 1;154(1):59–66. doi: 10.1006/taap.1998.8575. PMID: 9882592.

Long C, Yun LQ, Yuan MD, Al-Sultan IIA. The janus-faced biology of GPNMB: from tissue homeostasis to cancer pathogenesis. Front Mol Biosci. 2025 Oct 17;12:1664764. doi: 10.3389/fmolb.2025.1664764. PMID: 41180454; PMCID: PMC12575166.

Maddah M, Heidmann JD, Mandegar MA, Walker CD, Bolouki S, Conklin BR, Loewke KE. A non-invasive platform for functional characterization of stem-cell-derived cardiomyocytes with applications in cardiotoxicity testing. Stem Cell Reports. 2015 Apr 14;4(4):621–31. doi: 10.1016/j.stemcr.2015.02.007. Epub 2015 Mar 19. PMID: 25801505; PMCID: PMC4400609.

Morgenstern C, Lastres-Becker I, Demirdöğen BC, Costa VM, Daiber A, Foresti R, Motterlini R, Kalyoncu S, Arioz BI, Genc S, Jakubowska M, Trougakos IP, Piechota-Polanczyk A, Mickael M, Santos M, Kensler TW, Cuadrado A, Copple IM. Biomarkers of NRF2 signalling: Current status and future challenges. Redox Biol. 2024 Jun;72:103134. doi: 10.1016/j.redox.2024.103134. Epub 2024 Mar 30. PMID: 38643749; PMCID: PMC11046063.

Nishida N, Otsu M, Mizutani Y, Ishitsuka A, Mizukami Y, Inoue S. The glycoprotein GPNMB protects against oxidative stress through enhanced PI3K/AKT signaling in epidermal keratinocytes. J Biol Chem. 2025 Mar;301(3):108299. doi: 10.1016/j.jbc.2025.108299. Epub 2025 Feb 11. PMID: 39947468; PMCID: PMC11930081.

Ramadoss S, Qin J, Tao B, Thomas NE, Cao E, Wu R, Sandoval DR, Piermatteo A, Grunddal KV, Ma F, Li S, Sun B, Zhou Y, Wan J, Pellegrini M, Holst B, Lusis AJ, Gordts PLSM, Deb A. Bone-marrow macrophage-derived GPNMB protein binds to orphan receptor GPR39 and plays a critical role in cardiac repair. Nat Cardiovasc Res. 2024 Nov;3(11):1356–1373. doi: 10.1038/s44161-024-00555-4. Epub 2024 Oct 25. PMID: 39455836.

Seal S, Trapotsi MA, Spjuth O, Singh S, Carreras-Puigvert J, Greene N, Bender A, Carpenter AE. Cell Painting: a decade of discovery and innovation in cellular imaging. Nat Methods. 2025 Feb;22(2):254–268. doi: 10.1038/s41592-024-02528-8. Epub 2024 Dec 5. Erratum in: Nat Methods. 2025 Feb;22(2):447. doi: 10.1038/s41592-024-02578-y. PMID: 39639168; PMCID: PMC11810604.

Shen J, Wang X, Zhou D, Li T, Tang L, Gong T, Su J, Liang P. Modelling cadmium-induced cardiotoxicity using human pluripotent stem cell-derived cardiomyocytes. J Cell Mol Med. 2018 Sep;22(9):4221–4235. doi: 10.1111/jcmm.13702. Epub 2018 Jul 11. PMID: 29993192; PMCID: PMC6111808.

Sommerfeld-Klatta K, Jiers W, Rzepczyk S, Nowicki F, Łukasik-Głębocka M, Świderski P, Zielińska-Psuja B,Żaba Z,Żaba C. The Effect of Neuropsychiatric Drugs on the Oxidation-Reduction Balance in Therapy. Int J Mol Sci. 2024 Jul 3;25(13):7304. doi: 10.3390/ijms25137304. PMID: 39000411; PMCID: PMC11242277.

Wang J, Cao Y, Lu Y, Zhu H, Zhang J, Che J, Zhuang R, Shao J. Recent progress and applications of small molecule inhibitors of Keap1-Nrf2 axis for neurodegenerative diseases. Eur J Med Chem. 2024 Jan 15;264:115998. doi: 10.1016/j.ejmech.2023.115998. Epub 2023 Nov 29. PMID: 38043492.

